# Increased aggression in adult male rats withdrawn from chronic oral nicotine

**DOI:** 10.64898/2026.12.16.774254

**Authors:** Candace J. Burke, Kathy He, Adithi Sundarakrishnan, Rachel F. Tyndale, Paul B.S. Clarke

**Author notes:** Corresponding author: Paul B.S. Clarke, Department of Pharmacology and Therapeutics McGill University, 3655 Promenade Sir William Osler Montréal H3G 1Y6.

## Abstract

**Background:** The standard rat model of nicotine withdrawal, based on subcutaneous minipump infusion, features continuously high blood nicotine levels and typically produces *opioid-like* somatic signs of withdrawal. During abstinence from nicotine, smokers report that irritability and anger are prominent withdrawal symptoms.

**Aim:** To determine if withdrawal from chronic oral nicotine results in increased inter-male aggressive behaviour in adult rats.

**Methods:** In two experiments, male adult Long-Evans rats received chronic nicotine in their home-cage drinking water (0, 0.02, or 0.05 mg/ml) for 3 weeks. They were then assessed for spontaneous withdrawal using a battery of behavioural assays over 7 days. These assays included tests for somatic withdrawal signs, and social interactions in pairs of unfamiliar rats.

**Results:** The oral nicotine regimen resulted in median serum nicotine concentrations of 20 and 46 ng/ml in the lower-and higher-nicotine groups respectively, with no opioid-like somatic withdrawal signs detected. The higher-dose nicotine group became more aggressive than controls at 24-48 hours post-nicotine, whereas social play behaviour appeared normal.

**Conclusion:** Chronic oral nicotine exposure provided a circadian pattern of intake, with smoking-relevant blood nicotine levels. Here, we report withdrawal-associated behaviour of potential relevance to smoking – heightened aggression – without the opioid-like somatic withdrawal signs commonly reported using osmotic minipump-based methods.

## 1. INTRODUCTION

Only a small minority of smokers achieve lasting success using current smoking cessation pharmacotherapies (Rigotti et al., 2022). Attempts to quit typically fail within about one week (Hughes et al., 2004), with aversive withdrawal symptoms presenting a major obstacle to lasting abstinence (Piper, 2015). The standard animal model of nicotine withdrawal uses subcutaneous osmotic minipumps to deliver continuous infusions of nicotine to rats or mice, with withdrawal being elicited either by minipump removal or by acute injection of a nicotinic receptor antagonist (Malin & Goyarzu, 2009; Malin et al., 1992). Both “spontaneous” and antagonist-precipitated withdrawal are characterized by several behavioural changes, including anxiety-like behaviour, increased intracranial self-stimulation thresholds, hyperalgesia, and somatic withdrawal signs (Chellian et al., 2021; Hall et al., 2015; Malin & Goyarzu, 2009; Malin et al., 1992; Wills & Kenny, 2021). In this standard rodent model, these somatic withdrawal signs are *opioid-like*, both in physical appearance and pharmacology (Malin & Goyarzu, 2009). Notably, nicotine-withdrawn rats exhibit increased teeth-chattering/chews, writhes/gasps, ptosis, tremors/ shakes, and yawns – characteristic signs of opioid withdrawal (Schulteis et al., 1997). Opioid-like somatic signs could also be precipitated by acute injection of the opiate antagonist naloxone in most (Adams & Cicero, 1998; Carboni et al., 2000; Malin et al., 1993) but not all (Watkins et al., 2000) studies.

Tobacco smokers, in contrast, display a different array of withdrawal signs and symptoms, including anger and irritability (Hughes, 2007; Picciotto et al., 2015); the latter symptoms appear to reflect *nicotine* abstinence, as they can be counteracted by acute nicotine administration (West & Shiffman, 2001). In addition, acute opiate antagonist challenge does not generally precipitate a somatic opioid-like withdrawal syndrome in smokers (David et al., 2013; Eissenberg et al., 1996; McKee et al., 2009; Weinberger et al., 2007), but see (Krishnan-Sarin et al., 1999). Irritability associated with tobacco abstinence appears to reflect *nicotine* abstinence as it can be counteracted by acute nicotine administration (West & Shiffman, 2001).

The present study therefore aimed to establish a procedure that yields smoker-relevant withdrawal signs without opioid-like somatic manifestations. To this end, we gave rats forced-choice nicotine via their drinking water, aiming for blood concentrations comparable to those in human smokers. During the first week of withdrawal, each rat was subjected to a battery of behavioural tests. Since core DSM-5 symptoms of nicotine withdrawal include irritability, frustration and anger (American Psychiatric & American Psychiatric Association, 2013), we predicted that nicotine-withdrawn rats would become more aggressive, and thus more likely to escalate social interactions into bouts of fighting. These predictions were confirmed in both experiments.

## 2. MATERIALS and METHODS

### 2.1 Subjects

Experiment 1 used 58 Long Evans male rats (Charles River Laboratories, Kingston, NY, USA) weighing 150-175 g upon arrival. In Experiment 2, the 36 Long Evans male rats (Charles River) weighed 319-437 g at the start of the experiment and had previously been tested for the effects of chronic (2-week) oral nicotine and its withdrawal on operant responding for a visual stimulus. Experiment 2 started when the rats were 8 days nicotine-abstinent.

The animals in both experiments were pair-housed in a humidity- and temperature-controlled colony room. Home cage bedding consisted of laboratory-grade Beta Chip® (NEPCO, Warrensburg, NY). Rats were maintained on a reverse 12:12-h light/dark cycle with the lights off at 7h00. After 3 days of acclimatization, they were handled (1-2 min contact per rat) on two days, then every third - fourth day. Rats were weighed intermittently throughout the experiment. All testing was performed between 9h00 and 18h00, i.e. during the dark phase. Food and water were available *ad libitum* except during test sessions. Euthanasia was by CO_2_ exposure, except for blood collection (decapitation under pentobarbital anesthesia). All procedures were approved by the McGill Animal Care Committee in accordance with the guidelines of the Canadian Council on Animal Care.

### 2.2 Drugs and chemicals

Saccharin (o-benzoic sulfimide sodium salt hydrate, 99%, Alfa Aesar, Ottawa, ON) and (-)-nicotine di-(+)-hydrogen tartrate dihydrate (CAS 6019-06-3; Thermo Fisher Scientific, Ottawa, Ontario in Experiment 1, and TCI America, Portland, OR in Experiment 2, respectively) were used. Nicotine ditartrate dihydrate was dissolved in tap water to prepare 100x stock solutions (1.0, 2.0, 5.0 and 10.0 mg/ml), stored at −20 °C until use. Saccharin and nicotine tartrate solutions were prepared daily, using tap water. The final saccharin concentration was 1% w/v, and nicotine tartrate was dissolved in this 1% saccharin solution, with the final pH adjusted to 7.2 ± 0.1 using dilute NaOH. Nicotine concentrations were expressed as base.

### 2.3 Overview of experiments

As shown in Fig. 1, rats in each experiment were randomly allocated to three groups, each group receiving one of three oral nicotine concentrations, i.e. 0, 0.02 and 0.05 mg/ml. Each experiment comprised three main stages (i.e. dose ramp-up, maintenance, and abstinence), during which oral nicotine concentrations were first increased stepwise, and then kept constant for ∼3 weeks prior to withdrawal. Behavioural testing started on the final 1-2 days of chronic nicotine exposure and continued during several days of abstinence.

**Figure 1.**
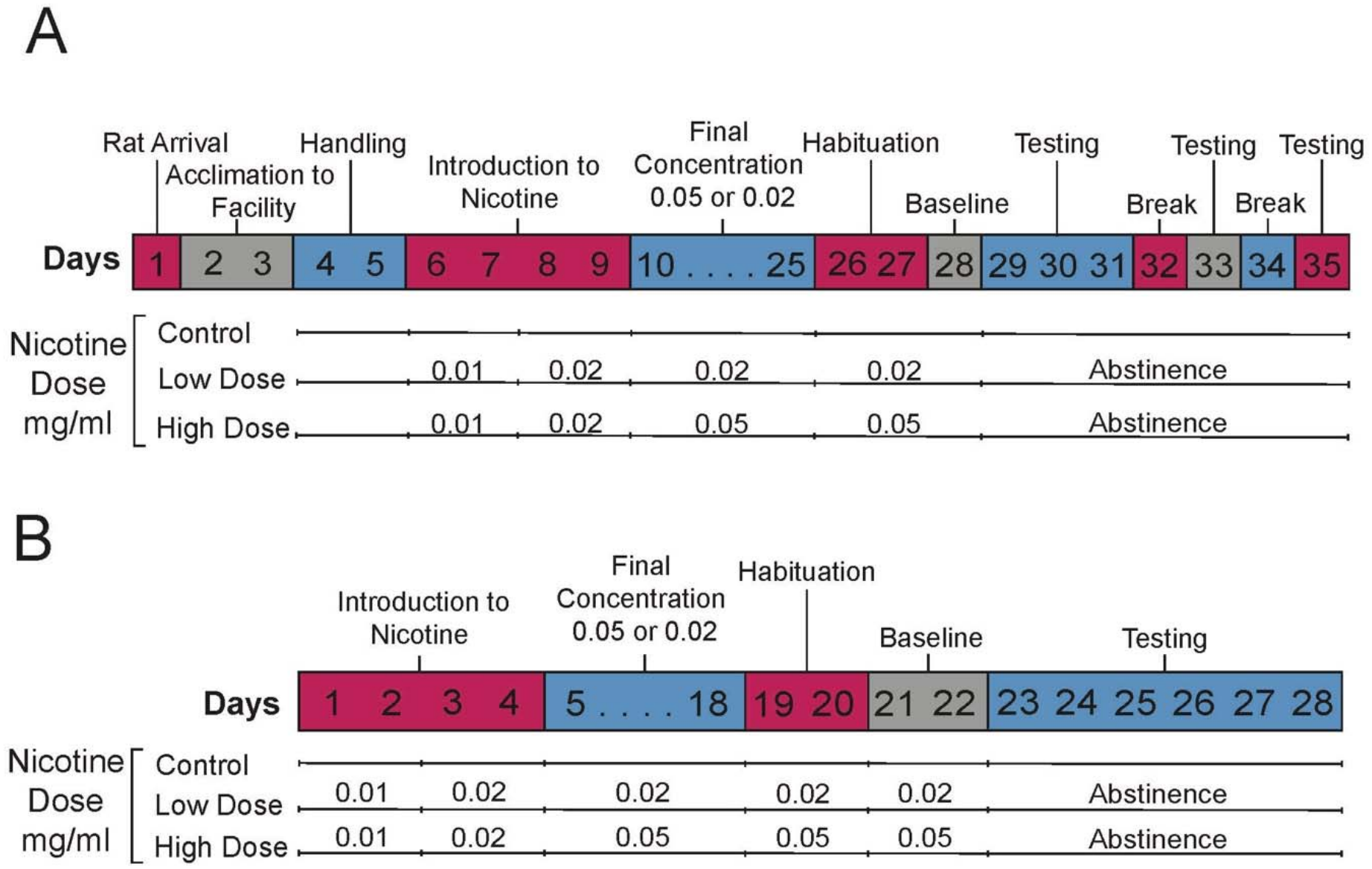
Experimental timelines. Timelines for Experiments 1 and 2 are shown in panels A and B, respectively.

Both Experiments 1 and 2 assessed aggressive and social play behaviours, and also the presence of somatic signs. Experiment 1 featured additional behavioural tests, i.e. short (5-min) tests: the splash test and a test of air-puff induced ultrasonic vocalization emission. Experiment 1 included tests on days 1, 2, 3, 5 and 7 post-nicotine. Experiment 2 was designed to replicate the transient withdrawal-induced aggression observed in Experiment 1, and hence was limited to an assessment of aggressive and social play behaviour during the final 2 days of nicotine exposure and on days 1-3 post-withdrawal.

### 2.4 Chronic treatment groups

#### Experiment 1 (*Fig. 1A*)

After the initial 3-day acclimation period, all 58 rats were maintained on 1% saccharin drinking water until the end of the nicotine exposure period. After two days of handling, both nicotine groups were exposed to a low dose of nicotine 0.01 mg/ml for two days and then 0.02 mg/ml for two days. The rats were then maintained on their final nicotine concentration (0.02 or 0.05 mg/ml) for 18 days. Towards the end of this phase, rats were habituated to the various testing chambers on two days (details below). Behavioural tests began with a baseline day occurring on the final day of nicotine exposure. Nicotine abstinence was initiated by replacing drinking solutions in all three groups with tap water, and subjects were then tested at 1, 2, 3, 5 and 7 days of abstinence.

Group assignment: Each subject was randomly assigned to one of three groups: the *control group* receiving 1% saccharin-water only (n = 16 rats); the *low nicotine group* receiving 0.02 mg/ml nicotine in 1% saccharin-water (n = 20); and the *high nicotine group* receiving 0.05 mg/ml nicotine in 1% saccharin-water (n = 22). Some animals were sacrificed at the end of nicotine exposure (low nicotine n=4, high nicotine n=6), for blood collection and analysis. All remaining subjects were tested behaviourally.

#### Experiment 2 (*Fig. 1B*)

The timeline and procedure were as in Experiment 1, except as follows. (1) Experiment 2 started when the rats were 8 days nicotine-abstinent (i.e. maintained on tap water only); when oral drug administration was resumed, individual subjects received the same nicotine concentration in the earlier experiment, i.e. 0, 0.02 or 0.05 mg/ml, depending on group (n = 12 rats/group). (2) Since the rats had already been exposed to 1% saccharin-water in a previous experiment, there was no initial saccharin-only habituation period. (3) Rats were maintained on their final nicotine concentrations for 20 (instead of 18) days. (4) Subjects received two (rather than one) baseline test days at the end of the nicotine exposure phase and were then tested only on days 1-3 of abstinence. (5) Only social interaction tests were performed. (6) Blood samples were not collected.

Group assignment: The 36 rats had previously participated in a nicotine withdrawal experiment. Experiment 2 started when the rats were 8 days nicotine-abstinent (i.e. maintained on tap water only). When oral drug administration was resumed, subjects received the same nicotine concentration as before (n=12 rats/group): *control group* - 1% saccharin water only, *low dose and high dose groups* - 0.02 and 0.05 mg/ml nicotine, respectively, also in 1% saccharin-water.

### 2.5 Daily home-cage fluid consumption

Drinking solutions were provided in plastic bottles equipped with stainless steel sipper tubes each containing a ball bearing to reduce spillage (model TD-100 Ancare Bellmore, NY). Measurements began on the first day of saccharin acclimation. For both experiments, drinking bottles were removed for weighing and replenishment between 10 and 11 am each day. A given bottle was used in the same cage. Fluid intake was measured by the difference in weight over the preceding ∼23-hour period, corrected for spillage. To estimate spillage, each bottle was weighed before and after being placed in an empty cage for 24 hours. Fluid intake was determined per cage rather than per rat; hence, n=8 for each group in Experiment 1, and n = 6 for Experiment 2.

### 2.6 Behavioral testing: daily procedure

Both experiments used the same procedures and test boxes. On each test day, rats were weighed and transported from the colony room to the experimental testing suite, and allowed to habituate in their home cages for 20-90 min. Each rat pair was first subjected to a 10-min social interaction test. Next, each rat was individually placed in an observation box for a 10-min assessment of somatic signs of withdrawal. In Experiment 1 only, two additional 5-min tests were performed following the somatic signs test. The first was a splash test, and the second was a test of air-puff induced ultrasonic vocalization emission (Knapp & Pohorecky, 1995). Findings from the latter test will be presented elsewhere.

### 2.7 Somatic withdrawal sign test: Experiments 1 & 2

Immediately following the social interaction test, each rat was individually placed in a clear Plexiglas test box (31 cm length x 37 cm width x 30 cm height) and video-recorded for 10 min. Video recordings were taken using an infrared-sensitive webcam (Saitor, HD 1080P) positioned directly in front of the testing chambers, under illumination provided by three infrared lights, one positioned overhead and two wall-mounted. As in the social interaction test, floor bedding was partially refreshed at the end of each test day.

### 2.8 Social interaction test (aggression and social play): Experiments 1 & 2

The social interaction tests occurred in an open field bounded by vertical melamine walls with no cover (60 cm length x 60 cm width x 53 cm height). The floor was covered with a thin layer of bedding. On the first day of habituation, bedding from all the home cages was mixed with an equal amount of clean bedding, and applied in a 1-2 cm layer on the floor. Thereafter, at the end of each testing day, half of the bedding was replaced with fresh bedding. Illumination was provided by two LED infrared lights (LONNKY, Tonton Security, Zhuhai, China), which were mounted to the ceiling on either side of a Panasonic video camera (model WV-BP330, 752 x 570 resolution). On each test day a given rat encountered an unfamiliar conspecific of similar weight (i.e. ± 50 g), randomly selected from the same group. Testing sessions lasted 10 min.

### 2.9 Blood collection and serum nicotine analysis

For Experiment 1, ten of the rats, 6 in the high dose group and 4 from the low dose group were taken on day 28, after 21 days of nicotine exposure, and were euthanized to obtain trunk blood for analysis of nicotine serum concentrations. The rats were sacrificed in the afternoon, towards the end of their dark cycle. Under pentobarbital (70 mg/kg i.p.) anesthesia, the rats were decapitated and trunk blood was collected in 15 ml centrifuge tubes (8-12 ml per sample), and immediately placed on ice. After the samples were allowed to clot for at least 10 min, samples were centrifuged at 4°C at 3000 × g for 10 min. Serum was divided into 0.2 ml aliquots and stored at −80°C for later assay.

Serum Analysis: Similar to the method described in (Roeder et al., 2024), nicotine and cotinine were extracted from serum following the addition of 100 µl of deuterium-labeled internal standards (±)-nicotine-d4 and (±)-cotinine-d3 (Cerilliant Corporation, Round Rock, TX, United States) at 20 ng/ml. The spiked samples were mixed with 1 ml 3% perchloric acid (Sigma–Aldrich, Oakville, Ontario, Canada) in water, the protein was removed by centrifugation at 5400 × g for 10 minutes and the supernatant was added to 3 mL 50% w/v tripotassium phosphate (Sigma–Aldrich) and extracted with 5 ml dichloromethane (Sigma–Aldrich). The organic phase was spiked with 300 µl 10% hydrochloric acid (Sigma–Aldrich) in methanol and evaporated under a stream of nitrogen. The dried samples were reconstituted in 300 µl initial mobile phase and 50 µl were analyzed by LC–MS/MS using a previously established method (Craig et al., 2014). For comparison, duplicate samples were analyzed at the Proteomics and Molecular Analysis Platform, Research Institute of the McGill University Health Center, Montreal.

### 2.10 Analysis of video recordings

Behavioural scoring was completed by coders who were blinded to group identity. *Somatic signs sessions.* In Experiment 1 yielded 288 video recordings, i.e. 3 groups x 16 rats/group x 6 test days. The following opioid-like somatic signs were scored: teeth-chattering/chews, writhes/gasps, ptosis, tremors/shakes, and yawns (Malin & Goyarzu, 2009). All somatic signs were counted and summed as an overall score, except ptosis, which if present, only received a score of 1 for the entire session. In Experiment 2, which used the same criteria for somatic sign scoring, 180 video recordings, 3 groups x 12 rats per group x 5 days were analyzed.

*Aggression and social play behaviour.* In Experiment 1, video recordings (MP4 format) of the social interaction test sessions were analyzed by CJB (144 files in total, i.e. 3 groups x 8 rat pairs/group x 6 days). In Experiment 2, recordings were analyzed by KH (88 files in total, i.e. 3 groups x 6 rat pairs/group x 5 days, with two missing files due to camera malfunction). Inter-rat aggression and social play behaviours were manually scored from each 10-min video recording, using frame-by-frame analysis of MP4 videos and video editing software (Avidemux, CC Attribution-Share Alike 4.0 International). To create an index of aggression, relevant behavioural events (Table 1) were individually counted and then aggregated. Non-aggressive behaviour was assessed by counting the occurrences of generally playful nape “attacks”, evasions and facing defences, which serve to quantify the number of interaction attempts (see Table 2 for details). To determine how the animals responded to these attempts, the number of evasions and facing defenses were each expressed as a percentage of the number of nape attacks (Himmler et al., 2013).

**Table 1.** Aggression-related behaviors.

| Behavior | Description |
|---|---|
| Mutual Upright | Both rats face one another while rearing up on their hind feet. From this position, they can sniff one another or actively push one another. |
| Bite | One animal delivers a bite on its partner, typically on the lower flanks or rump. |
| Lateral Display | To avoid a nape attack from the partner, one rats uses the rear side of its body to block and prevent attacks. |
| Kick | One animal uses one leg to strike the partner, typically on the side. |
| Tail Rattle | Rapid side-to-side movement of the tail while the tail lays against the floor. |

**Table 2.**
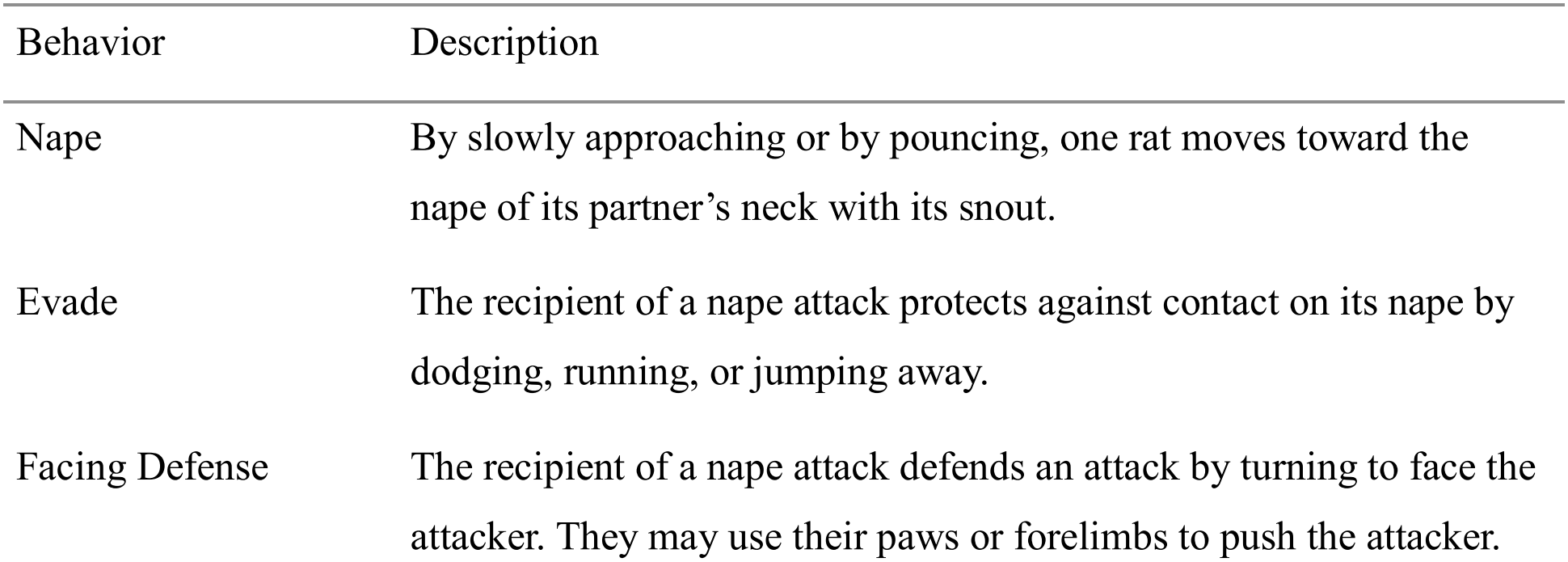
Social play-related behaviors.

### 2.11 Statistics

Statistical software (Systat v11, SPSS, Chicago, IL) was used. The variables of interest were: fluid consumption, body weight, serum nicotine and cotinine concentrations, somatic withdrawal signs, number of aggressive behaviours, number of nape attacks, and number of evasions and facing defences (both as a proportion of the number of nape attacks). Fluid consumption was determined per cage (containing two animals) and then converted to ml/rat/day, with mean ± SEM based on cage as the experimental unit. Parametric statistical tests were used when assumptions appeared met; heteroscedasticity and outliers were assessed by Hartley’s Fmax test and Grubbs’s test, respectively. Two-way ANOVA was performed on the social behaviour data, using the factors GROUP (i.e. control, low- and high-dose) and TESTDAY (i.e. all test days including pre-abstinence baseline). For ANOVA, the experimental unit was rat pair. Since each test session featured a unique pairing of unfamiliar partners, TESTDAY was treated as a between-subject factor. Between-group comparisons were made with independent t-tests or Mann-Whitney U tests, as appropriate. No correction was made for multiple comparisons, but the significance threshold was set at p<0.01 (2-tailed) in all analyses, with p=0.01-0.05 considered as statistical trends.

## 3. RESULTS

### 3.1 Fluid and nicotine intake

In Experiment 1, both nicotine groups drank less than the control group (Supplemental Fig. S1A). This difference appeared stable across the 19 days of exposure to the final nicotine concentrations. During this period, the fluid intakes in the control, low-dose and high-dose groups were, respectively: 39.6 ± 2.4, 28.6 ± 2.0 and 26.2 ± 1.7 ml/rat/day (mean ± SEM). Compared to the control group, this represents a significant reduction of 28% and 34%, respectively (t= 3.52, df 16, p=0.0028 and t=4.66, df 17, p=0.0002). Nicotine intake was 2.0 ± 0.1 and 4.5 ± 0.3 mg/kg/day for the low- and high-dose groups, respectively (n=10-11 rat pairs/group).

Experiment 2 confirmed a suppressive effect of nicotine (Supplemental Fig. S1B). In this experiment, fluid intake was additionally measured during the abstinence period, after all groups were reverted to saccharin-free tap water. This transition did not appreciably change fluid intake in the control group which was previously maintained on 1% saccharin-water. In addition, fluid intake in the nicotine group did not return to control-group levels during the first few days of abstinence. Fluid intakes averaged across the days of final-dose nicotine exposure were 34.0 ± 2.0, 23.8 ± 1.2 and 20.4 ± 0.9 ml/rat/day (control, low- and high-dose groups, respectively, n=6 cages). Thus, the low- and high-dose nicotine groups again drank considerably less than the control group (30% and 40% reduction, respectively: t= 4.30, df 10, p=0.0016; t=6.04, df 10, p=0.0001). The nicotine intake was 1.1 ± 0.1 and 2.5 ± 0.1 mg/kg/day for the low- and high-dose groups, respectively (mean ± SEM, n=6 rat pairs/group).

### 3.2 Body Weight

During the drug exposure period, all rats gained weight, and both nicotine groups gained less weight compared to the control group (Supplemental Fig. S2A, S2B). The nicotine groups recovered little if any of their difference in weight during the first few days of withdrawal. In Experiment 1, body weights (averaged across days of nicotine exposure) were as follows: 311 ± 5, 282 ± 3 and 289 ± 4 g (mean ± SEM, n=16, 20, and 22 rats/group; control, low-dose and high-dose, respectively). Compared to the control group, this represented a reduction of 9% and 7%, respectively (t= 5.11, df 34, p<0.0001 and t= 3.66, df 36, p=0.0008). Experiment 2: During the drug exposure period, mean body weights were 419 ± 10, 418 ± 12 and 406 ± 7 (control, low- and high-dose groups, respectively, n=12 rats/group). During the drug exposure period, the two nicotine groups weighed slightly (i.e. 0.3 and 3.2%) less than the control group, but these differences were not statistically significant (t-tests, p > 0.2).

### 3.3 Serum nicotine and cotinine

Only Experiment 1 provided serum concentrations of nicotine and its major metabolite cotinine. Median (and range) nicotine values for the low-and high-dose groups were, respectively, 20 (15-29) ng/ml and 46 ng/ml (14-97). Corresponding median and range values for cotinine were 149 (133-179) ng/ml and 283 ng/ml (190-424). Despite these apparent between-group differences, statistical comparisons did not reach the 1% significance threshold (Mann-Whitney tests: U=18, p= 0.2 for nicotine, U= 24, p=0.0105 for cotinine). Given the high inter-rat variability of nicotine values, particularly in the high-dose group, a duplicate sample from each rat was measured independently in two different laboratories (i.e. Tyndale lab, University of Toronto, and Proteomics and Molecular Analysis Platform, Research Institute of the McGill University Health Center, Montreal). The results from the two assays agreed sufficiently well (Pearson r=0.97) to show that the assay itself introduced minimal variability.

### 3.4 Somatic Withdrawal Signs

Opioid-like somatic signs were virtually absent in both experiments. Thus, the median number of signs was zero in all three groups on each test day, and no rat manifested somatic signs in more than one test session. Only three kinds of somatic signs were seen: yawns, teeth chattering, and body shakes. These rarely-seen behaviours also occurred on pre-abstinence test days and in the zero-dose control group, and were not related to nicotine abstinence.

### 3.5 Aggression

In both experiments, the high-dose group, but not the low-dose group, became transiently more aggressive during abstinence (Fig. 2 A, B). In Experiment 1, increased aggression was statistically significant on the first and second days of withdrawal (Mann-Whitney U tests *vs.* control group: U=6 and 4, p=0.0059 and 0.0031, respectively), whereas the low-dose group showed no such difference (p>0.3 on each day of withdrawal). In Experiment 2, increased aggression was again evident only in the high-dose nicotine group (Fig. 2B). However, this group showed a significant increase only on the second of the three withdrawal days (Mann-Whitney U=0.0000, p=0.0039).

**Figure 2.**
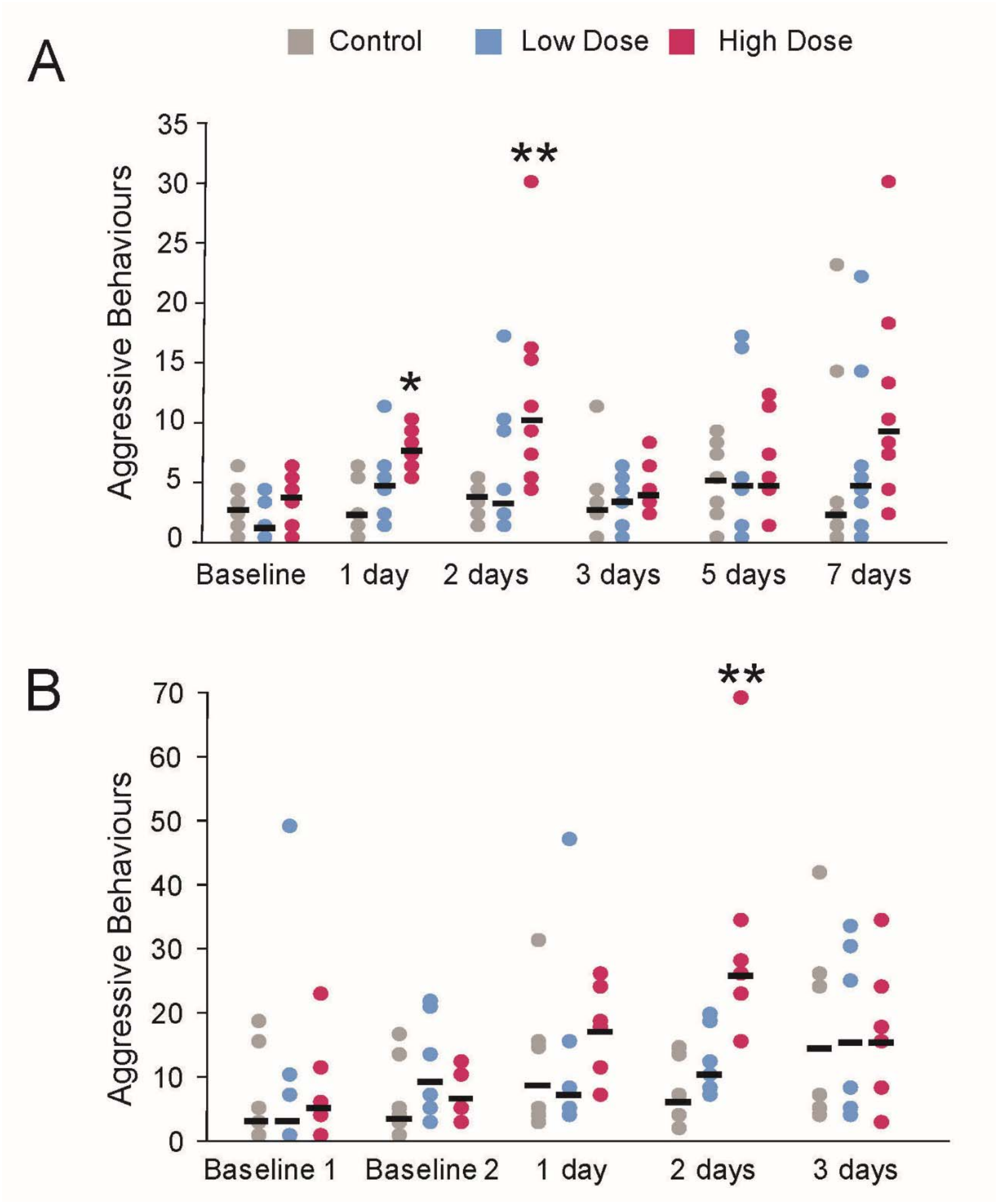
Aggressive behaviours. Data for Experiments 1 and 2 are shown in panels A and B, respectively. Behavioural events were summed for each rat pair across the 10-min test sessions. Each dot represents a rat pair. Horizontal lines show median values. n=8 and 6 rat pairs/group for Experiments 1 and 2, respectively. **p<0.01, Mann-Whitney U tests vs. control group.

### 3.6 Social play behaviour

Three variables were analyzed: (1) number of nape attacks, (2) number of evasions, expressed as a proportion of nape attacks, and (3) number of facing defences as a proportion of nape attacks. Overall, there were no detectable between-group differences in these variables in either experiment (Fig. 3). Two-way ANOVA was performed only for nape attacks and facing defences (GROUP main effects p=0.0566 to 0.9148; GROUP x TESTDAY p=0.717-0.8235), whereas the evasions measure, which did not obey ANOVA assumptions, was analyzed by Mann-Whitney U tests (i.e. control *vs.* each nicotine group, on any test day).

**Figure 3.**
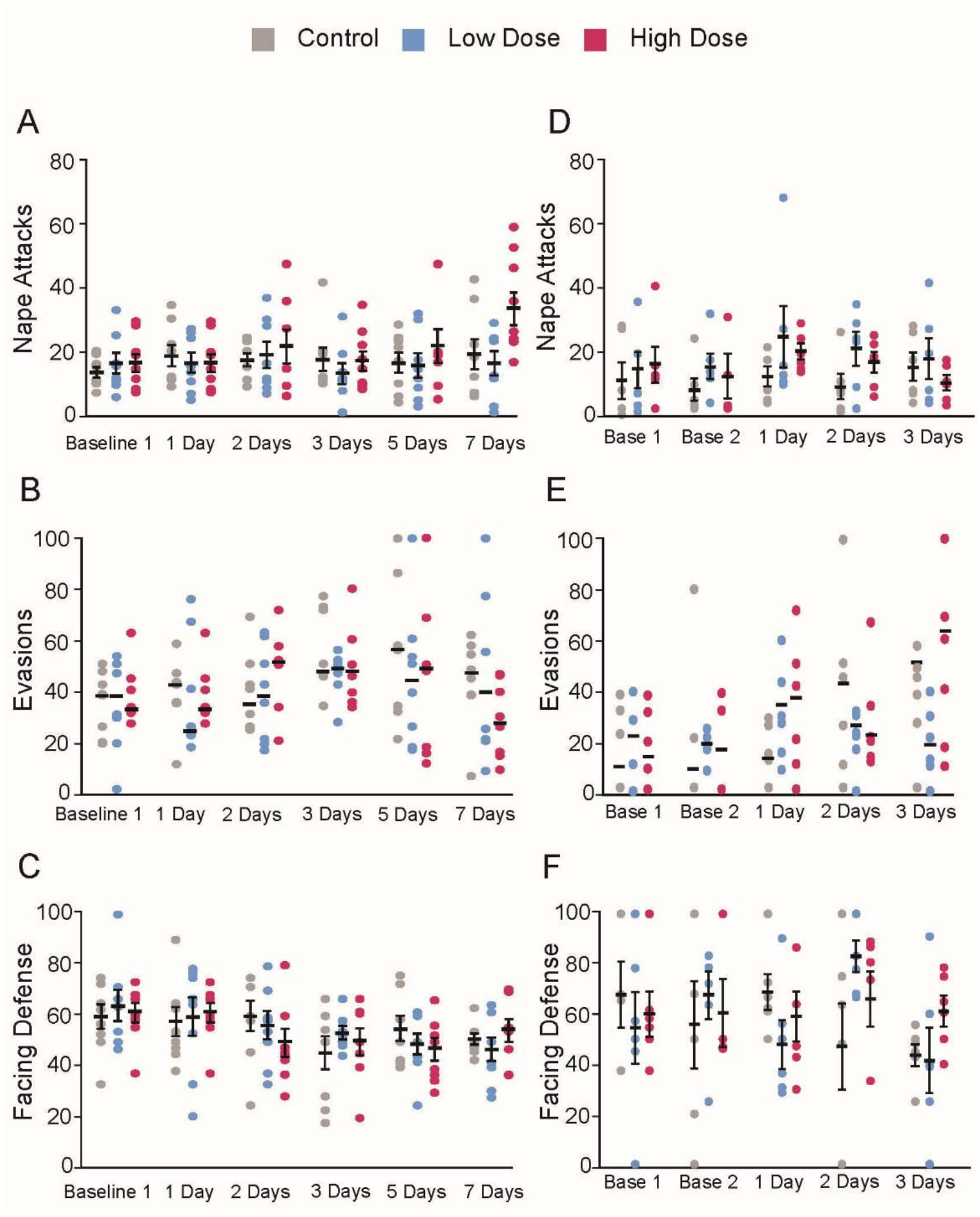
Social interaction behaviours. Data are shown for Experiments 1 (panels A, B, C) and 2 (panels D, E, F). Panel A and D: Number of nape attacks made by each pair during the 10-min sessions. Panel B and E: Percentage of nape attacks that were responded by an evasion. Panel C and F: Percentage of nape attacks that were responded by a facing defence. Each dot represents a rat pair. Horizontal lines show mean ± SEM (panels A, C, D, and F) or median (panel B and E) values. n=8 and 6 rat pairs/group for Experiments 1 and 2, respectively.

## 4. DISCUSSION

### 4.1 Novel findings

Previous attempts to detect withdrawal signs in adult rats after chronic *oral* administration have been largely unsuccessful. Thus, aside from a few reports of opioid-like somatic signs (see below), other measures (i.e. locomotion, plasma corticosterone, and pain sensitivity) have yielded predominantly negative findings (Balfour, 1980; Stolerman et al., 1973; Zhang et al., 2021). Exceptionally, a withdrawal effect (locomotor depression) was identified in one study, but blood cotinine concentrations were high, suggesting that nicotine concentrations were likely beyond the smoking range (Birdogan et al., 2021). Aggressive responses have also been reported in rats tested in the bottlebrush provocation assay during abstinence from nicotine vapour (Kallupi et al., 2018). However, without a nicotine-naïve control group, it is unclear whether these responses reflected withdrawal signs *per se*. Hence, to our knowledge, aggression has not previously been demonstrated as a nicotine withdrawal sign – in either rats or mice.

Our main novel findings are therefore as follows. After chronic oral nicotine exposure, abstinent rats become more aggressive, without expressing opioid-like withdrawal signs. This increase in aggression peaked on the second day of withdrawal and was not accompanied by detectable changes in social play behaviour. As discussed below, serum nicotine concentrations were comparable to those of moderate to heavy smokers.

### 4.2 Methodological aspects

#### Body weight

Rats receiving chronic nicotine via osmotic minipump at the standard dose of 3.2 mg/kg/day SC tend to lose little or no weight compared to nicotine-free controls (Malin et al., 1992). In the present study, rats that were maintained on oral nicotine tended to gain weight more slowly than controls, but the resultant weight difference was small (10% or less). It is unknown whether lowered food consumption or increased energy expenditure contributed to this mild weight-reducing effect.

#### Saccharin

To mitigate the inherent aversiveness of nicotine solutions, 1% saccharin was added to all drinking solutions. This relatively high concentration, which is intended to mask the taste of nicotine, has been used in several previous studies (Bordia et al., 2008; Liu & Grigson, 2005). This 1% concentration is reported to be motivationally neutral in Long-Evans rats (Tordoff et al., 2008), and in our study removing saccharin from the drinking water during the abstinence period did not appreciably alter fluid intake in the control group. Although saccharin withdrawal has been reported to induce behavioural signs including aggression (Belozertseva et al., 2004), this phenomenon has, to our knowledge, only been reported at a lower concentration (0.1%) that is rewarding (Tordoff et al., 2008).

#### Daily fluid intake

As previously reported in oral nicotine studies (Bagdas et al., 2019), daily fluid intake was suppressed by nicotine. This decrease was 28% and 34% (Experiment 1) and 30% and 40% (Experiment 2) in the low- and high-dose groups, respectively. It is possible that the 1% saccharin did not completely mask the aversive flavor of nicotine. Nevertheless, the nicotine-exposed animals did not appear dehydrated, perhaps because nicotine can increase water retention by promoting vasopressin release (Aubert et al., 1987).

#### Diurnal rhythm

Rats naturally drink mostly during the dark (active) phase, and oral nicotine does not appear to disrupt this diurnal rhythm; available evidence suggests that rats still consume more than 90% of their fluid in this phase (Kita et al., 1985). Oral nicotine administration thus produces a diurnal pattern of drug exposure, approximating the pattern of nicotine exposure experienced by smokers – in sharp contrast to the continuous infusion provided by standard osmotic minipumps.

#### Daily nicotine intake

Daily nicotine intake was roughly proportional to the oral nicotine concentration. For the 0.02 and 0.05 mg/ml groups, these values were 2.0 ± 0.1 and 4.5 ± 0.3 mg/kg/day in Experiment 1. Corresponding values in Experiment 2 were about 30% lower (1.4 ± 0.1 and 3.2 ± 0.1 mg/kg/day). Reflecting this, the animals in Experiment 2 were almost 50% heavier, yet they drank around 20% less than in Experiment 1.

#### Serum nicotine and cotinine

Median serum nicotine concentrations in Experiment 1 were 20 and 46 ng/ml in the low- and high-dose groups, respectively, reflecting the differences in intake. Serum nicotine concentrations in Experiment 2 were not measured, but may have been somewhat lower, since (1) daily nicotine intake was approximately 30% less, (2) nicotine elimination rates are insensitive to body weight (Craig et al., 2014; Vieira-Brock et al., 2013). The measured nicotine concentrations were very similar to previously reported values in rats given comparable concentrations of nicotine to drink (Bagdas et al., 2019; Schneider et al., 2010). As in these previous studies, we found considerable inter-rat variability in serum nicotine concentrations. Much of this variability presumably reflects differences in the delay between last drink and blood collection, combined with the drug’s relatively short (∼1 hour) elimination half-life in rats (Craig et al., 2014; Vieira-Brock et al., 2013). Our median *cotinine* concentration (283 ng/ml in the high-nicotine group) was comparable to at least one previous study (Perez et al., 2015).

How do our serum concentrations compare to those reported in a typical cigarette smoker? Habitual smokers experience a range of blood nicotine concentrations across the day, with a plateau established by early afternoon, with intermittent cigarette-associated peaks superimposed (Hukkanen et al., 2005). While venous serum/plasma concentrations can reach 50 ng/ml shortly after a cigarette (Hukkanen et al., 2005), trough (i.e. between-cigarette) concentrations tend to be around 15-20 ng/ml in moderate smokers (Benowitz et al., 2012; Lawson et al., 1998).

### 4.3 Opioid-like somatic withdrawal signs

The vast majority of rat studies of nicotine withdrawal have employed continuous administration (3 mg/kg/day) via subcutaneous osmotic minipump, an approach which typically produces spontaneous opioid-like signs of withdrawal in adult rats (Chellian et al., 2021; Malin & Goyarzu, 2009); (Schulteis et al., 1997). These withdrawal signs are problematic, for two reasons: they potentially complicate the interpretation of concurrent behavioural changes, and they are not seen in abstinent smokers (see Introduction). Hence, the absence of opioid-like somatic withdrawal signs represents a clear advantage of our oral nicotine procedure.

It is currently unclear which procedural factors promote, or protect against, the development of opioid-like withdrawal signs. Here, we discuss three factors: rat stock, nicotine exposure level, and chronicity. The present study was unusual in using Long-Evans rats; most previous nicotine withdrawal studies have used either Sprague-Dawley or Wistar rats (Chellian et al., 2021). While direct inter-stock comparisons appear lacking in adult rats, it has been reported that in adolescent rats, opioid-like somatic signs following nicotine minipump administration were less prominent in Long-Evans than in Sprague-Dawley rats (Hamilton et al., 2010).

In terms of overall exposure, our serum nicotine concentrations were lower than in typical minipump studies. The median nicotine concentration in our high dose group was 46 ng/ml in Experiment 1 and, as discussed above, presumably somewhat lower in Experiment 2. While the standard minipump-based nicotine (3.2 mg/kg/day) regimen typically produces blood concentrations of ∼50-70 ng/ml (Beck et al., 2024; Benwell et al., 1995; O’Dell et al., 2006) such high blood concentrations are not required for spontaneous opioid-like withdrawal signs, as the latter can also be produced by minipump doses of only 1 mg/kg/day (Grieder et al., 2010; Malin et al., 1992; Semenova et al., 2018).

Another difference between oral and minipump approaches is the temporal pattern of drug delivery. Standard minipumps maintain stable nicotine concentrations across the day-night cycle. Oral nicotine intake, in contrast, is episodic and largely restricted to the dark phase (see above). In a study that compared osmotic minipumps providing continuous *vs.* intermittent (12/24h) nicotine delivery, opioid-like nicotine withdrawal signs only occurred after continuous infusion (Semenova et al., 2018). Against this, opioid-like spontaneous somatic signs have also been reported in rats withdrawn from chronic oral nicotine with this diurnal exposure pattern (Bagdas et al., 2023; Birdogan et al., 2021; Perez et al., 2015).

### 4.4 Aggression and social play behaviour

Our central finding is that rats became more aggressive towards an unfamiliar conspecific during withdrawal from chronic oral nicotine. This increased aggressivity was restricted to the higher-dose (0.05 mg/ml) group, and to the first one or two days of abstinence. In smokers, as in our rodent procedure, self-reported symptoms of anger/irritability/frustration tend to peak within the first week (Hughes, 2007), and may emerge within hours of abstinence (Hendricks et al., 2006). In the present study, the withdrawal-induced aggression was also behaviourally specific, in that social play behaviour appeared unaffected. This negative finding is broadly consistent with most previous reports of social behaviour, which have all used non-oral nicotine dosing regimens (Cheeta et al., 2001; Der-Avakian & Markou, 2010; E. E. Irvine et al., 2001; Elaine E Irvine et al., 2001). In the present study, nicotine-abstinent rats made as many playful (nape) attacks as the control group, suggesting that they were no less motivated to interact (Vanderschuren et al., 2016). Further, the proportion of attacks that were punctuated by an evasion (Himmler et al., 2013) did not differ between groups, indicating that during nicotine abstinence the rats were not simply truncating their play sequences. The proportion of facing defenses, one possible defensive technique (Himmler et al., 2013), was also unaffected, suggesting that nicotine-abstinent rats did not change how they chose to defend when attacked.

### 4.5 Strengths and limitations

A major strength of our oral nicotine procedure is that it avoids opioid-like somatic withdrawal signs, while providing a way to model a major problem for smokers: the negative affective symptoms of anger/irritability/frustration. Tobacco abstinence-associated aggression and agitation are not only evident in self-reports but can also be studied in the laboratory, providing scope for translatability (Cherek et al., 1991; Parrott & Zeichner, 2001).

An advantage of using rats *vs.* mice is that the nicotine elimination half-life is longer in rats (i.e. ∼1 hour *vs.* 6-7 min), and similar to the 1-4 hour half-life seen in smokers (Craig et al., 2014; Matta et al., 2007; Vieira-Brock et al., 2013). Another potential advantage of our procedure is that it provides a diurnal fluctuation of nicotine concentrations, resulting in 24-h cycles of mild abstinence, as experienced in smokers. Procedures employing oral nicotine solutions are necessarily more laborious than the surgical implantation and removal of osmotic minipumps, but they are also less physically invasive. Since the rats in our study were forced to drink nicotine solutions, the procedure may have caused some stress; this aspect could possibly be mitigated by providing a choice between nicotine and water, as achieved in adolescent rats (Bagdas et al., 2023). A disadvantage of our procedure is that since rats are pair-housed and share the same water bottle, nicotine intake cannot be determined for individual subjects.

Several methodological improvements could be envisaged. In the existing procedure, rat pairs are changed between days to maintain unfamiliarity, preventing the use of a repeated measures design. It would therefore be worth exploring the use of fixed pairs of rats. In the present procedure, statistical power also suffers because the experimental unit is the rat *pair* rather than the individual rat; this issue could potentially be overcome by using a separate group of “stimulus” rats to provide interaction partners. An additional practical improvement would be to shorten the duration of chronic nicotine exposure, if possible. Finally, adapting the existing procedure to female rats represents an important future goal.

### 4.6 Conclusions

In conclusion, we report a new method to assess nicotine withdrawal in male rats, devoid of somatic opioid-like withdrawal signs. Our model uses oral consumption of nicotine that increased aggression within the first one or two days of withdrawal. Several methodological modifications could potentially increase throughput. This approach addresses a significant obstacle to smoking cessation and offers possibilities for translation between rodents and human subjects.

## Acknowledgments

We thank all Clarke lab members for providing comments on the manuscript, and Ari Gritsas at the Proteomics and Molecular Analysis Platform, Research Institute of the McGill University Health Center, for performing confirmatory nicotine assays. P. Clarke is also a member of the Center for Studies in Behavioral Neurobiology at Concordia University, Montreal. RFT acknowledges her Canada Research Chair in Pharmacogenomics and the assistance of Maria Novalen.

## Data availability statement

Numerical data used in this manuscript are available via this link [https://figshare.com/articles/dataset/_b_Increased_aggression_in_adult_male_rats_withdrawn_from_chronic_oral_nicotine_b_/34328607]. Video recordings will be shared upon reasonable request.

## Author contributions

CJB and PBSC conceptualized and designed the study. CJB, KH and AS performed the experiments. CJB and KH scored the behavioural events in video recordings. RFT analyzed serum nicotine and cotinine measurements. CJB and PBSC analyzed the data and wrote the original draft, which was edited and finally approved by all authors. PBSC supervised the study.

## Ethical considerations

All experiments comply with the current laws of Canada. All research procedures were reviewed and approved by the McGill Animal Care Committee in accordance with the guidelines of the Canadian Council on Animal Care.

