## Supplemental Material for "Increased aggression in adult male rats withdrawn from chronic oral nicotine"

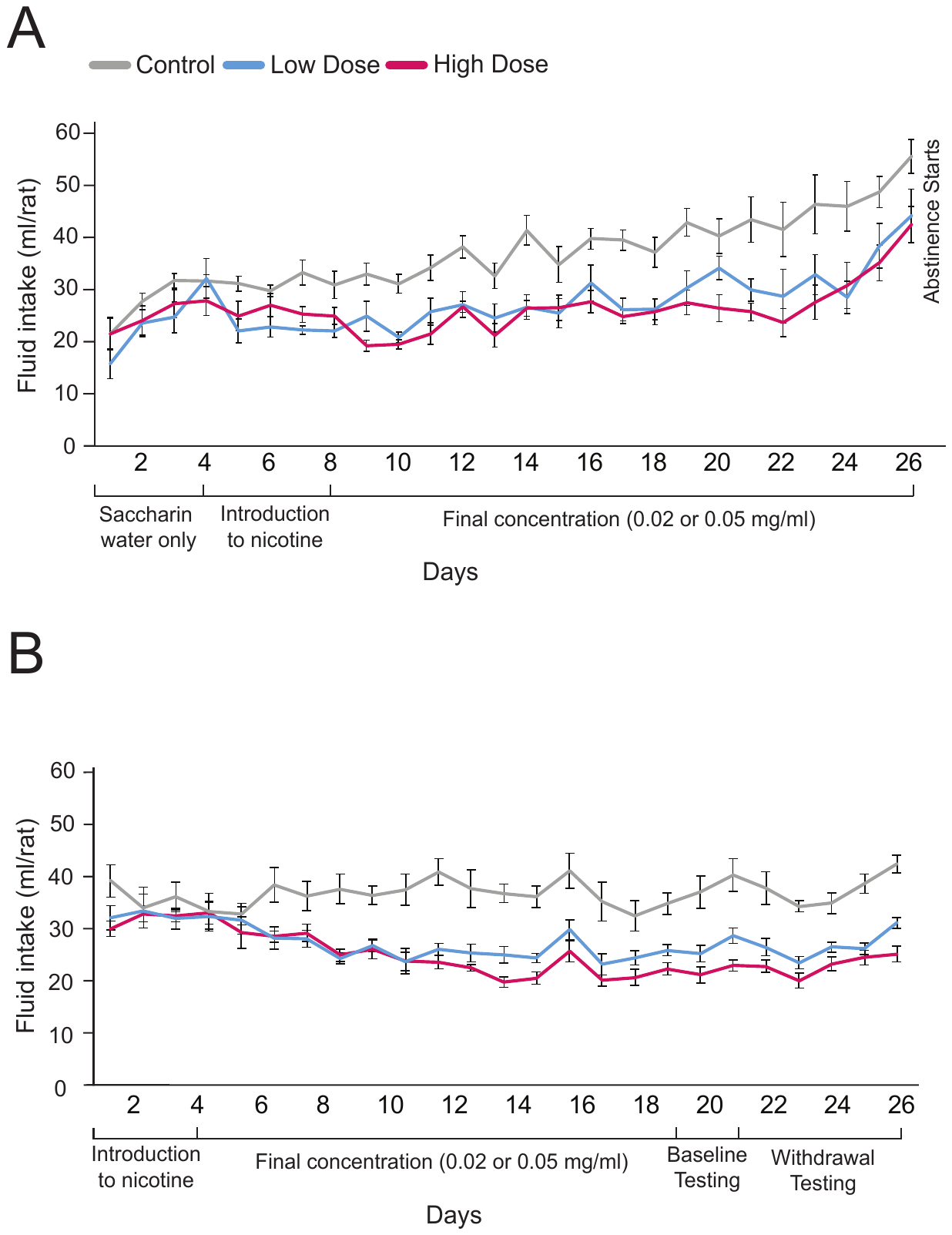

**Supplemental Fig. S1.** **Fluid consumption in Experiments 1 and 2** (panels A and B, respectively). Fluid consumption was determined per cage (containing two animals) and then converted to ml/rat/day. For Experiment 1, fluid intake data include the rats used for blood collection as well as from rats subjected to behavioural tests. The initial phase (i.e. introduction to nicotine) comprised two days of access to 0.01 mg/ml nicotine followed by two days of access to 0.02 mg/ml. In Experiment 2, rats had already been acclimated to 1% saccharin-water in a previous experiment. Mean ± SEM are shown (n=8-11 and n=6 cages/group in Experiments 1 and 2, respectively).

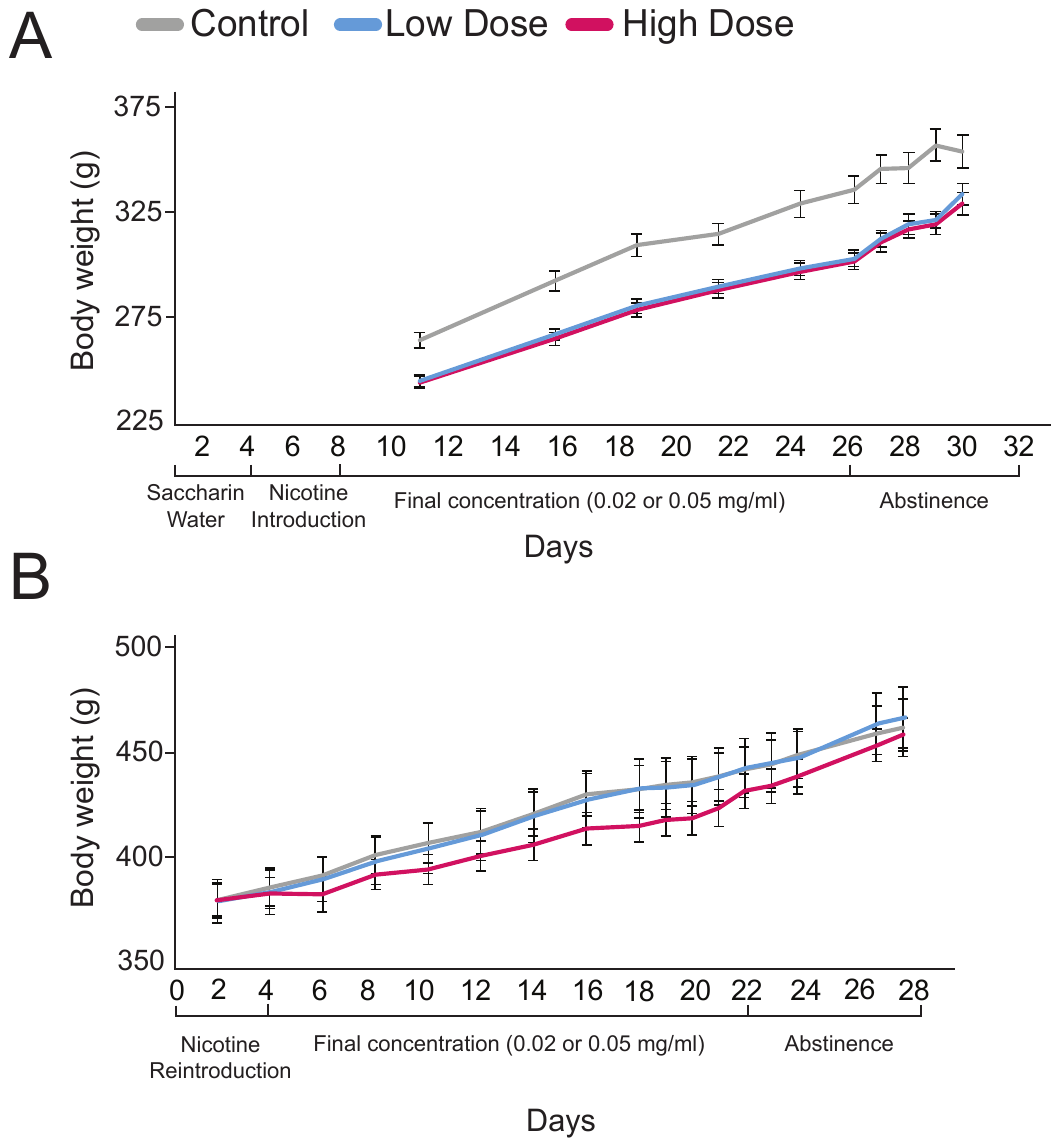

**Supplemental Fig. S2*.* Body weights in Experiments 1 and 2** (panels A and B, respectively). The mean ± SEM values are shown for each group, except that several days of data were lost in Experiment 1. The x-axis in Panel A shows the following stages. (1) Introduction to saccharin-water for all three groups. (2) Introduction to nicotine. The two nicotine groups were given access to saccharin-water containing 0.01 mg/ml nicotine for two days, subsequently raised to 0.02 mg/ml for two more days. (3) Chronic maintenance on the final nicotine concentration, i.e. 0, 0.02 or 0.05 mg/ml depending on group. (4) Abstinence, during which all three groups were given only tap water to drink. In Experiment 2 (Panel B), the rats had already been acclimated to 1% saccharin-water and nicotine in a previous experiment, so introduction to saccharin was omitted. Experiment 1: n=16, 20, 22 rats in the control, low and high nicotine groups, respectively. Experiment 2: n=12 rats in all groups.
